# ALS/FTD-Associated UBQLN2 Mutation Impairs Homeostatic Clearance of mtDNA-Containing Mitochondria Prior to Neurodegenerative Pathology

**DOI:** 10.64898/2026.12.11.773339

**Authors:** Dorothy Benton, Marina Pilger, Juliet Goldsmith

## Abstract

ALS/FTD are related fatal neurodegenerative disorders characterized by progressive loss of motor neurons in the spinal cord and motor cortex or excitatory neurons of the frontal cortex. These diseases develop for years with mild or no overt symptoms, and often by the time of diagnosis interventions are too late to slow or prevent the disease course. Thus, understanding the early cellular processes preceding neurodegeneration is critical both for developing new diagnostic biomarkers and identifying therapeutic intervention points. Using iPSC-derived neurons carrying the ALS/FTD-associated UBQLN2 P506T mutation, we investigated the impact of impaired proteostasis on mitochondrial metabolism prior to overt neurodegenerative pathology. Using autophagic flux measurements, live- and fixed-imaging, and autophagosome enrichment assays, we identified a defect in the basal autophagic clearance of mitochondria containing mitochondrial DNA (mtDNA), without changes to overall autophagy biogenesis or degradation rates. The observed changes to proteostasis occur in the absence of changes in neuronal viability, synaptic activity, or TDP-43 aggregation, indicating that impaired homeostatic mitochondrial turnover precedes hallmark disease phenotypes. Reduced autophagic engulfment of mitochondria did not increase the overall number of mitochondria, but increased mtDNA amount, reliance on oxidative phosphorylation for energy production, and mitochondrial reactive oxygen species production. UBQLN2 P506T neurons have increased sensitivity to caspase activation following age-related stresses, which could be mitigated by pharmacological restoration of mtDNA levels. Together, these findings identify defective homeostatic clearance of mtDNA-containing mitochondria as an early consequence of UBQLN2-associated proteostasis dysfunction that drives bioenergetic remodeling, oxidative stress, and neuronal vulnerability prior to overt neurodegenerative pathology. We identify mitochondrial metabolic rewiring as an early consequence of specific deficits in the homeostatic autophagy of mitochondria containing mtDNA in an in vitro genetic model of Amyotrophic Lateral Sclerosis (ALS) and frontotemporal dementia (FTD).

## Introduction

Amyotrophic lateral sclerosis (ALS) and frontotemporal dementia (FTD) are progressive neurodegenerative disorders that exist on a clinicopathologic spectrum and share substantial genetic and molecular overlap. Although ALS is primarily characterized by degeneration of upper and lower motor neurons and FTD by degeneration of frontal and temporal cortical networks, both disorders exhibit common pathological features including impaired proteostasis, mitochondrial dysfunction, altered RNA metabolism, and neuroinflammation (Butti & Patten, 2019; Guillot et al., 2021; Liu & Wang, 2017; Sasaki, 2011). A major challenge in understanding disease pathogenesis is that these common pathways have been identified in symptomatic or end-stage tissues, making it difficult to identify initiating mechanisms. As a result, the earliest cellular events that establish neuronal vulnerability remain poorly defined.

Evidence from metabolic studies increasingly suggests that disruption of cellular energy homeostasis is a central component of ALS and FTD pathogenesis. Patients with ALS exhibit systemic metabolic abnormalities including altered glucose utilization and changes in lipid metabolism and importantly, metabolic alterations via FDG-PET can be detected prior to degenerative phenotypes (Dorst et al., 2023; Fayemendy et al., 2021; Zanovello et al., 2022). Transcriptomic analyses have repeatedly identified metabolic and mitochondrial pathways among the most dysregulated processes in vulnerable neuronal populations (Buhour et al., 2017; Dalakas et al., 1987; Harvey et al., 2024; Lehto et al., 2024; O’Neill et al., 2025; Schweingruber, 2012; Tam et al., 2019). Defects in oxidative phosphorylation (OXPHOS), mitochondrial dynamics, reactive oxygen species production, and mitochondrial DNA (mtDNA) maintenance have been reported across both sporadic and familial forms of disease, pointing to altered mitochondrial regulation as another key genetic driver of ALS/FTD (Gautam et al., 2022; Kawamata & Manfredi, 2017; Obrador et al., 2021; Onesto et al., 2016). Whether this represents adaptive responses to early cellular stress or a contributing factor to neurodegeneration disease progression, as well as the mechanisms behind these changes, remain poorly understood.

Mitochondrial positioning and content are tightly regulated in highly energy dependent neurons. Mitochondria are closely positioned near synapses and are responsible for driving local ATP production to support the highly energetic synapses, primarily through OXPHOS (Ghosh et al., 2025; Pathak et al., 2015; Rangaraju et al., 2014). On the other hand, glycolysis is the primary means of glucose metabolism in neuronal cell bodies. This partitioning of different means of ATP production is thought to be protective against the accumulation of reactive oxygen species (ROS), a biproduct of OXPHOS (Wei et al., 2023). Mitochondrial DNA (mtDNA) is required for expression of core respiratory-chain subunits and alterations in mtDNA abundance or integrity can directly influence oxidative phosphorylation capacity. Misbalance of mitochondrial and nuclear encoded subunits is associated with proteotoxic stress and increased reactive oxygen species (Ekstrand et al., 2004; Gustafsson et al., 2016; Larsson et al., 1998; Song et al., 2021; Soto et al., 2022). Neurons display partitioning of mitochondria containing mtDNA; the majority of mitochondria containing mtDNA present in the cell body with only 10-20% of mitochondria containing mtDNA in the axons (Hirabayashi et al., 2024), although how this is maintained remains unclear. mtDNA copy number and mutational burden have been examined in both ALS and ALS/FTD patient cohorts, but conclusions were conflicting, and no single model has been determined (Codron et al., 2026; Keeney & Bennett Jr, 2010; Nie et al., 2025; Russell et al., 2026; Stoccoro et al., 2020; Wei et al., 2017). However, the combined results indicate that dysregulation of mtDNA homeostasis may contribute to mitochondrial dysfunction across disease subtypes or at different times in disease development.

Similar to mitochondrial dysfunction, impairments in proteostasis and removal of damaged proteins and organelles is a common feature of ALS/FTD, and disease-causing mutations in genes involved in cargo recognition, autophagosome maturation, lysosomal function, and organelle turnover have been directly linked to familial forms of ALS/FTD (Benatar et al., 2019; Nguyen et al., 2019; Wong & Holzbaur, 2015). It is thought that neurons are particularly dependent on autophagy and proteosome-mediated degradation because they must preserve mitochondrial function and protein integrity throughout decades of post-mitotic life. Yet how disruptions to proteostasis directly contribute to neurodegenerative disease progression is complex and multifactorial. While defects in autophagic quality-control pathways, especially the clearance of damaged mitochondria by mitophagy, have been extensively implicated in neurodegenerative disease progression, and in ALS/FTD models (Madruga et al., 2021), considerably less is known about how disruptions in autophagy affect metabolic dysfunction during the earliest stages of disease.

Mutations in the ubiquitin-like protein ubiquilin-2 (UBQLN2) provide an opportunity to investigate how early disturbances in protein quality control lead to changes that predispose for neurodegeneration. First identified as a cause of X-linked dominant ALS and ALS/FTD, UBQLN2 mutations produce clinically heterogeneous disease characterized by variable age of onset, disease progression, and cognitive involvement (Deng et al., 2011; Gellera et al., 2013; Gkazi et al., 2019; Renaud et al., 2019; Thumbadoo et al., 2025; Williams et al., 2012). UBQLN2 is expressed in most vertebrates and belongs to the Ubiquilin family of proteostasis regulators which contain an N-terminal ubiquitin-like domain, a C-terminal ubiquitin-associated domain, and central STI1-like repeats that mediate interactions with molecular chaperones (Chen et al., 2019; Harman & Monteiro, 2019; Hjerpe et al., 2016; Marín, 2014; Massey et al., 2004; Seok Ko et al., 2004). Furthermore, UQBLN2 has a very strongly predicted LC3-interacting (LIR) motif sequence at amino acids 270-275 (Jacomin et al., 2016). Through these domains, UBQLN2 functions as a molecular shuttle linking ubiquitinated cargo to both the proteosome and autophagy degradation pathways and has been implicated in proteasomal degradation (Chang & Monteiro, 2015), endoplasmic-reticulum-associated degradation (Xia et al., 2014), stress responses, and protein quality-control networks.

Disease-associated mutations in UBQLN2 have been proposed to impair multiple aspects of proteostasis through loss of proteasome function, which can directly lead to alterations in lipid metabolism (Liu et al., 2026; Medinas et al., 2017; Webster et al., 2017), and toxic gain of function phase separation behavior (Chang & Monteiro, 2015; Dao et al., 2018; Teyssou et al., 2017), often found colocalizing with cytoplasmic aggregates containing p62/SQSTM1, a key autophagy adaptor protein (Rothenberg et al., 2010). Furthermore, UBQLN2 inclusions have been identified in post-mortem patient tissue samples from C9ORF72-driven familial disease and potentially in some sporadic cases, suggesting that disruptions to UBQLN2 function may be more prevalent than in solely UBQLN2 mutation driven disease (Brettschneider et al., 2012; Gkazi et al., 2019). These phase-separated aggregates can have multiple consequences, including disrupting proper mitochondrial function (Lin et al., 2021). Loss of Ubiquilin function has also been reported to impair autophagosome formation, lysosomal acidification, and autophagic flux. These studies have linked UBQLN2 mutations to impaired autophagy in transformed cell lines, Drosophila models, and transgenic rodents (N’Diaye et al., 2009; Şentürk et al., 2019; Wu et al., 2020). Whether ALS-associated UBQLN2 mutations affects autophagy cargo selection in human neurons remains unknown.

Here, we investigated the consequences of the ALS/FTD-associated UBQLN2 P506T mutation in human induced pluripotent stem cell-derived neurons prior to the appearance of classical neurodegenerative phenotypes. Although UBQLN2 has previously been linked to broad defects in proteostasis and autophagy, we find that ALS-associated UBQLN2 mutation does not impair global autophagic activity in human neurons at this early timepoint. Instead, UBQLN2 mutant neurons exhibit impaired basal autophagic clearance of mitochondria containing mitochondrial DNA (mtDNA) despite preserved global autophagic activity, neuronal viability, synaptic activity, and absence of TDP-43 pathology. Defective mitochondrial turnover is accompanied by accumulation of mtDNA-containing mitochondria, increased dependence on oxidative phosphorylation, elevated mitochondrial reactive oxygen species production, and enhanced susceptibility to cellular stress. Restoration of mitochondrial quality control through pharmacological enhancement of mitophagy mitigates neuronal vulnerability, supporting a functional relationship between impaired basal mitochondrial clearance and stress sensitivity. Together, these findings identify selective disruption of homeostatic mitochondrial turnover as an early consequence of UBQLN2 dysfunction and suggest that mitochondrial metabolic remodeling precedes many of the pathological hallmarks traditionally associated with ALS and FTD.

## Results

### UBQLN2 P506T iNeurons accumulate ubiquitin and TDP-43 early, prior to pathology

We utilized iPSC-derived cortical-like glutamatergic neurons (iNeurons) to model the early ALS/FTD disease state with a genetically identical control. iPSCs containing the UBQLN2 P506T mutation inserted into the genome by CRISPR editing were differentiated into iNeurons and cultured for 14 days. Both wildtype and UBQLN2 P506T iNeurons expressed glutamatergic marker v-Glut1 (Supplemental Figure 1A) and displayed similar synaptic development and function (Supplemental Figure 1B-D). As UBQLN2 delivers ubiquitinated proteins to the proteasome, we investigated if our mutant displayed loss of function effects on clearance of ubiquitinated proteins. UBQLN2 P506T iNeurons had increased cytoplasmic ubiquitin levels (Figure 1 A-B). UBQLN2 mutations are associated with both gain-of-function and loss-of-function effects due to mutant protein’s tendency to form toxic aggregates (Lin et al., 2022; Safren et al., 2024). P506T did not impact overall UBQLN2 protein expression as both wildtype and mutant iNeurons expressed UBQLN2 at similar levels, nor were UBQLN2 cytoplasmic aggregates observed (Figure 1C-E).

**Figure 1:**
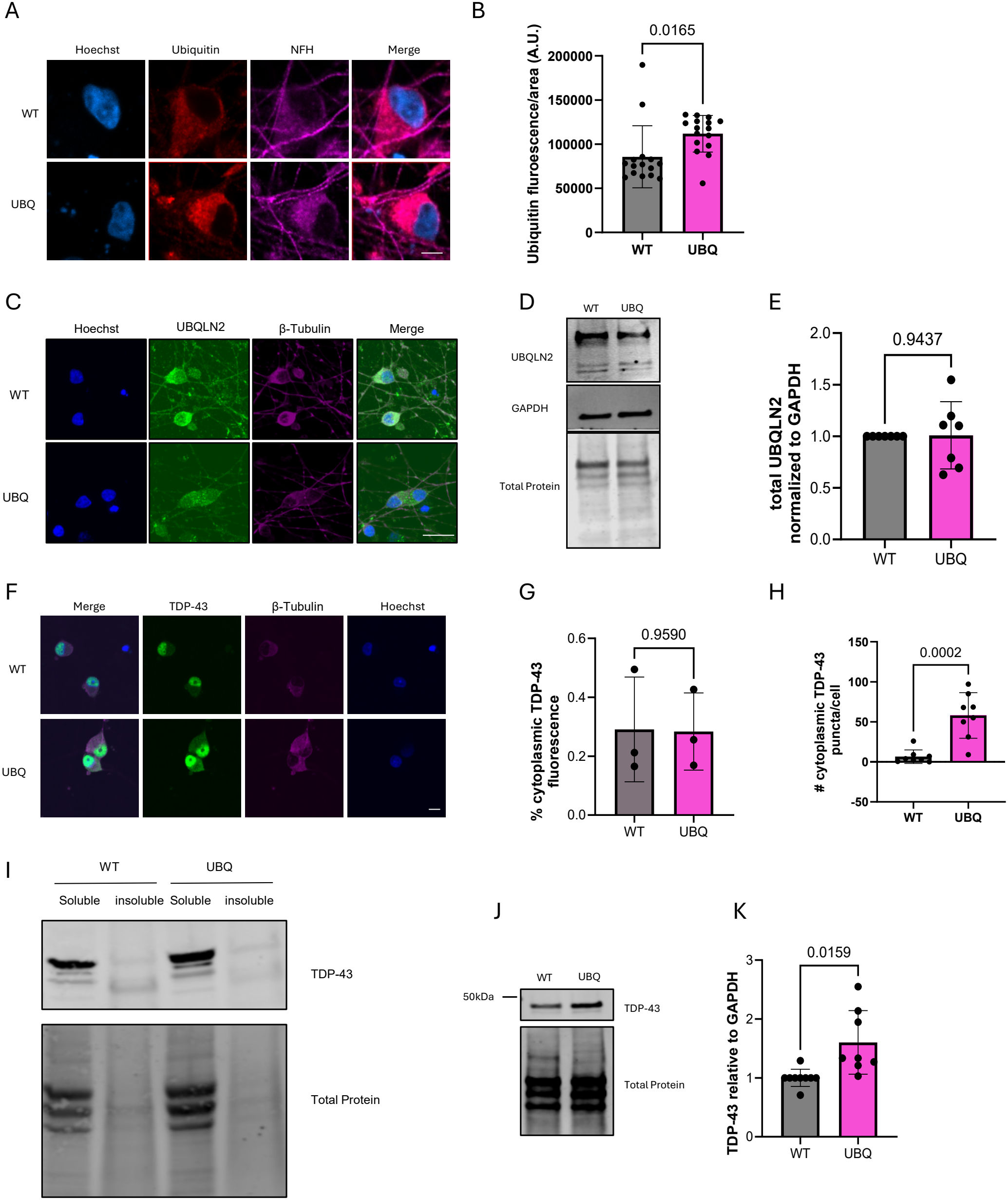
UBQLN2 P506T iPSC-derived neurons display impaired proteostasis but not ALS/FTD pathology. (A) Representative ICC for mono- and poly-ubiquitinated proteins (FK2) in UBQLN2 P506T iNeurons. Scalebar = 5µm. (B) Quantification of ubiquitin fluorescence intensity per Neurofilament H area. n=1, p value calculated by unpaired t test. (C) Representative UBQLN2 assessed by ICC. Scalebar = 10 µm. (D) Western Blot analysis of UBQLN2 protein levels. (E) Quantification of UBQLN2 protein levels, normalized to GAPDH. n=1, p value calculated by unpaired t test. (F) Representative TDP-43 expression assessed by ICC. Scalebar = 10 µm (G) Percentage of TDP-43 located in the cytoplasm, compared to total cell intensity (% = cyto/(cyto +nuc)) n=3, p value calculated by unpaired t test. (H) Quantification of TDP-43 puncta per cell. (I) Western Blot analysis of TDP-43 present within the soluble and insoluble protein fractions. (J) Western Blot analysis of TDP-43 protein levels. (K) Quantification of TDP-43, normalized to GAPDH. n=8, p value calculated by unpaired t test.

Next, we looked for evidence of ALS/FTD pathology. TDP-43 is commonly mislocalized from the nucleus to the cytoplasm where it can form insoluble aggregates in neurodegenerative disease, found in an estimated 95% of ALS and 50% of FTD patients (Ho et al., 2024). Although there were more TDP-43 cytoplasmic puncta, there were no differences in TDP-43 nuclear intensity, overall percent of TDP-43 in the cytoplasm, or solubility (Figure 1G-I). All together, total TDP-43 protein levels were higher in UBQLN2 P506T iNeurons (Figure 1J, K).

### UBQLN2 P506T iNeurons display specific differences in autophagy of mtDNA-containing mitochondria

UBQLN2 mutations have previously been reported to decrease autophagosome acidification (Wu et al., 2020). To determine the impact of UBQLN2 P506T on autophagosome formation and degradation in neurons, we utilized an autophagic flux assay where neurons were treated with Bafilomycin A (100nM) for 6 hours. We did not observe a change in LC3-II levels either before or after Bafilomycin A treatment in UBQLN2 P506T iNeurons compared to wildtype, and in fact, saw a slight increase the change in LC3-II levels, suggesting slightly elevated rates of autophagic turnover (Figure 2A, B). There was no difference in p62/SQSTM1 levels. (Figure 2C). To investigate autophagic flux in live cells, we used a lipidated LC3-specific live cell dye in combination with a pH sensitive LC3 dye and found no difference in the percent of acidified autolysosomes (Figure 2E, F). Taken together, this data demonstrates no UBQLN2 P506T-mediated loss in the rate of autophagosome biogenesis or degradation in iNeurons.

**Figure 2:**
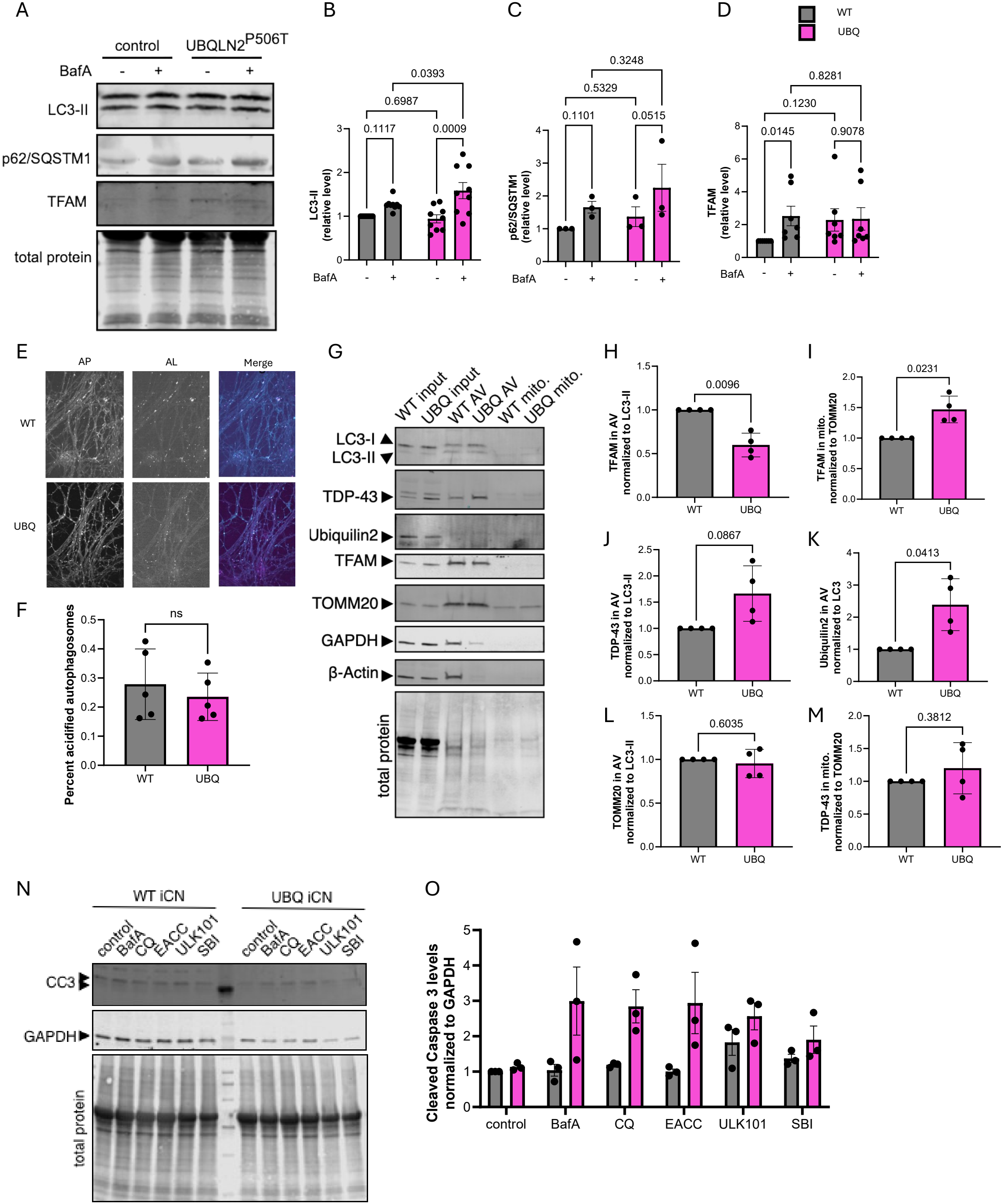
UBQLN2 P506T affects autophagy cargo selection, not biogenesis or degradation, in iNeurons (A) Representative immunoblot of autophagy flux assay. Cells were treated with Bafilomycin A (100 nM) for 6 hours and levels of LC3-II, p62/SQSTM1, and TFAM were assessed by Western blot. (B) Quantification of LC3-II (lower band) levels. n=9, p value calculated by two-way ANOVA. (C) p62/SQSTM1 levels. n=3, p value calculated by two-way ANOVA. (D) TFAM levels, all normalized to GAPDH levels. n=7, p value calculated by two-way ANOVA. (E) Representative still image from live-cell imaging of autophagosomes (AP, DAPRed) and acidified autophagosomes (AL, DALGreen) (F) Quantification of percentage of acidified autophagosomes (DALGreen positive) out of total autophagosomes (DAPRed positive). n=5, p value calculated by unpaired t test. (G) Autophagic vesicles (AV) and mitochondria (mito) were enriched by centrifugation. Contents were assessed by western blot. (H) Quantification of TFAM in autophagic vesicles, normalized to LC3-II. n=4, p value calculated by unpaired t test. (I) Quantification of TFAM in mitochondria, normalized to TOMM20. n=4, p value calculated by unpaired t test. (J) Quantification of TDP-43 in autophagic vesicles, normalized to LC3-II. n=4, p value calculated by unpaired t test. (K) Quantification of Ubiquilin 2 in autophagic vesicles, normalized to LC3-II. n=4, p value calculated by unpaired t test. (L) Quantification of TOMM20 in autophagic vesicles, normalized to LC3-II. n=4, p value calculated by unpaired t test. (M) Quantification of TDP-43 in mitochondria, normalized to TOMM20. n=4, p value calculated by unpaired t test. (N) Representative immunoblot of cleaved Caspase-3 levels in wildtype and UBQLN2 P506T iNeurons following treatment with autophagy inhibitors Bafilomycin A (BafA, 100nM), Chloroquine (CQ, 10μM), EACC (20μM), ULK101 (1μM), or SBI-0206965 (SBI, 10μM) for 4h. (O) Quantification of cleaved-Caspase 3 levels normalized to GAPDH. n=3.

We next asked if changes to the basal cargo of autophagosomes occurred in UBQLN2 P506T neurons. Neuronal autophagy engulfs mitochondria containing mtDNA marked by TFAM, a stably associated mtDNA transcription factor and DNA compactor, as a homeostatic cargo (Alam, 2003; Goldsmith et al., 2022; Larsson et al., 1998). In wildtype neurons, Bafilomycin A treatment blocks the degradation of autophagy cargo, and leads to an increase in the overall amount of TFAM. However, in UBQLN2 P506T neurons, we observed a higher level of TFAM that was insensitive to Bafilomycin A treatment (Figure 2A, D).

To determine if this was due to an impairment of autophagic engulfment of mtDNA-containing mitochondria, we isolated autophagic vesicles (AVs) and mitochondria through differential centrifugation and investigated the contents by immunoblot (Figure 2G). We found decreased amounts of TFAM in AVs from UBQLN2 P506T iNeurons compared to wildtype (Figure 2H), while the levels of TFAM within mitochondria was increased (Figure 2I). With the same method, we compared if there were alterations to engulfment of TDP-43 or UBQLN2. Although TFAM was decreased within AVs, the levels of both TDP-43 and UBQLN2 within AVs were increased (Figure 2J, K), and the level of the mitochondrial marker TOMM20 was unchanged (Figure 2L). TDP-43 has been reported to traffic to the mitochondria when aberrantly localized in the cytoplasm, and cause mitochondrial damage (Yu et al., 2020). However, the amount of TDP-43 in the mitochondrial fraction between the two groups at this timepoint was unchanged (Figure 2M).

We next tested whether the UBQLN2 P506T iNeurons had an increased reliance on autophagy. We measured cleaved Caspase 3 levels, an apoptotic marker, following a short treatment with a panel of autophagy inhibitors that affect both lysosomal degradation and autophagosome biogenesis, and found that UBQLN2 P506T iNeurons had elevated cleaved Caspase 3 compared to the wildtype neurons following all inhibitors, suggesting an increased reliance on autophagy for survival (Figure 2N, O).

### UBQLN2 P506T iNeurons have increased mtDNA and reliance on oxidative phosphorylation

We evaluated the number of mtDNA-containing mitochondria in wildtype and UBQLN2 P506T iNeurons by immunocytochemistry of mitochondrial marker TOMM20 and TFAM (Figure 3A-C). While there was no significant difference in the number of mitochondria per cell area, there was significantly more TFAM immunofluorescence within the mitochondrial area. Additionally, more double-stranded DNA puncta per neurite area (marked by NFH) were observed (Supplemental Figure 1E, F). To determine whether the increased TFAM was due to increased mtDNA replication, we performed a EdU incorporation assay (Supplemental Figure 1G, H). There was no difference in the amount of EdU incorporation, determined by EdU colocalized with TOMM20, suggesting that mtDNA replication rates are equal between wildtype and UBQLN2 P506T iNeurons, and that the increased amount observed is due instead to impairments in degradation.

**Figure 3:**
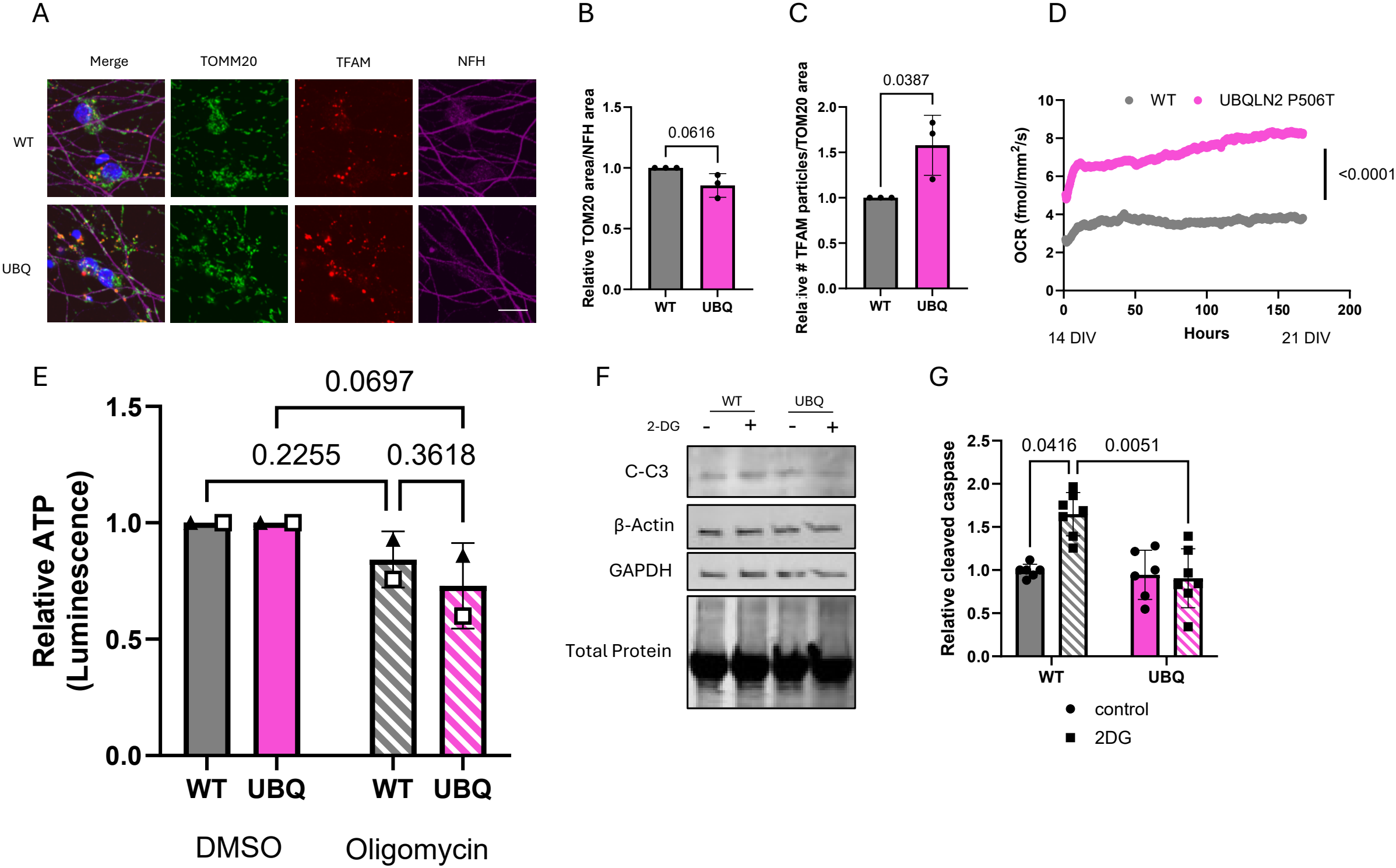
UBQLN2 P506T iNeurons have increased mtDNA and increased OXPHOS. (A) Representative ICC of mitochondria (marked by TOMM20) and mtDNA (marked by TFAM). Scalebar = 10 µm. (B) Quantification of mitochondria (marked by TOMM20) per neurite (marked by neurofilament H) area. n=3, p value calculated by unpaired t test. (C) Quantification of the relative number of TFAM particles per mitochondrial area (marked by TOMM20). n=4, p value calculated by unpaired t test. (D) Oxygen consumption rate of WT and UBQLN2 P506T iNeurons from day 14 in vitro to day 21 measured with the Resipher. n=2, p value calculated by unpaired t test. (E) Decrease in intracellular ATP (measured by luciferase signal) after ATP synthase inhibitor Oligomycin (10 µM) treatment for 5 hours. n=2, p value calculated by two-way ANOVA. (F) Western Blot analysis of cleaved Caspase-3 after treatment with 2-deoxy-D-glucose (4mM) for 4 hours to block glycolysis. (G) Quantification of cleaved Caspase-3 normalized to GAPDH. n=6, two-way ANOVA.

Thirteen essential subunits of oxidative phosphorylation (OXPHOS) are encoded by mtDNA while the rest are nuclear encoded. Coordination of these two sets of genes must be tightly controlled, especially in high-energy neurons. Misbalance of mitochondrial and nuclear encoded subunits is associated with proteotoxic stress and increased reactive oxygen species (Song et al., 2021; Soto et al., 2022). Despite the increase in mtDNA levels, we saw no difference in protein expression levels of either mtDNA-encoded or nuclear-encoded OXPHOS proteins (Supplemental Figure 1I) between wildtype and UBQLN2 P506T iNeurons.

We next investigated whether the increase in mtDNA had a functional impact on the metabolism of the neurons. To investigate OXPHOS in UBQLN2 P506T iNeurons, we measured oxygen levels in the media continuously by Resipher and calculated the consumption rate from day 14 to day 21 post differentiation in culture. Throughout the experiment, UBQLN2 P506T iNeurons consumed more oxygen than wildtype (Figure 3D).

To determine whether the increased oxygen consumption reflected an increased reliance on mitochondrial OXPHOS compared to glycolysis for ATP production, we treated iNeurons with oligomycin, an ATP synthase inhibitor and measured cellular ATP using a luminescent indicator. UBQLN2 P506T iNeurons had a larger decrease in cellular ATP after oligomycin treatment, indicating a higher percentage of ATP is produced by OXPHOS (Figure 3E). To test whether the UBQLN2 P506T iNeurons as a result had a reduced dependence on glycolysis, we treated iNeurons with 2-deoxy-D-glucose (2-DG) to inhibit glycolysis. Wildtype iNeurons were more sensitive to glycolysis inhibition as measured by increased cleavage of Caspase-3 (Figure 3F, G), while UBQLN2 P506T iNeurons were unaffected. Taken together, this data suggests that UBQLN2 P506T iNeurons shift to a reliance on OXPHOS compared to glycolysis.

### Restoring mitochondrial homeostasis protects UBQLN2 P506T iNeurons from glutamate toxicity

Excess OXPHOS can lead to production of reactive oxygen species (ROS). UBQLN2 P506T had significantly higher mitochondrial superoxide formation as measured by MitoSOX fluorescence, indicating metabolic dysfunction caused by overactive OXPHOS ATP production (Figure 4A, B). To determine if the increased ROS production was due to the higher levels of TFAM, we treated iNeurons with Urolithin A, to stimulate removal of mitochondria by mitophagy (Andreux et al., 2019; Ryu et al., 2016). Treatment with Urolithin A reduced the levels of TFAM in the UBQLN2 P506T neurons back to wildtype levels (Figure 4C-E). Urolithin A rescued mitochondrial ROS production, measured by MitoSOX superoxide fluorescence (Figure 4F, G).

**Figure 4:**
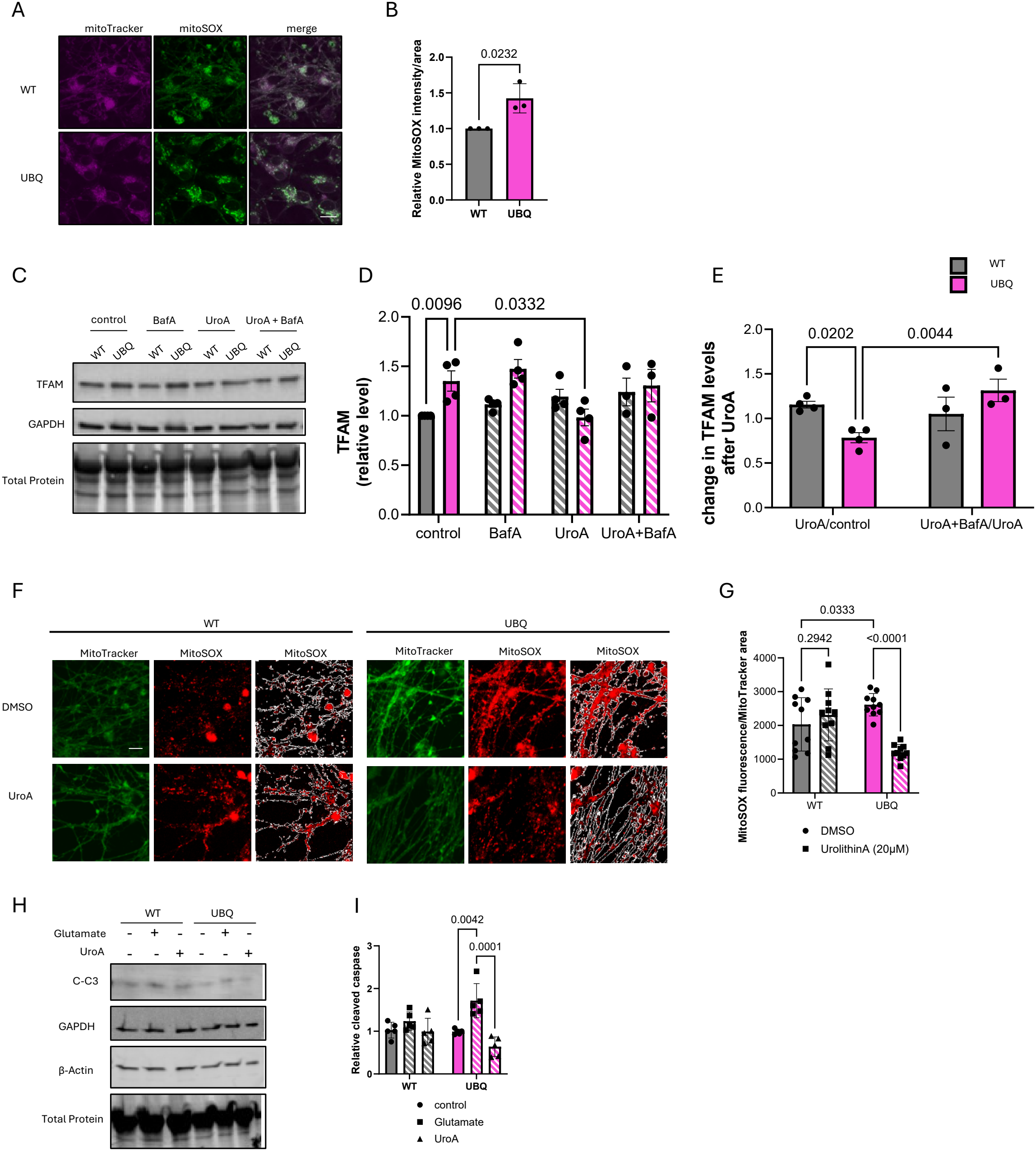
UBQLN2 P506T increases in TFAM lead to higher mitochondrial ROS levels and sensitivity to glutamate stress (A) Live cell imaging of mitochondrial ROS detected by MitoSOX Green and mitochondrial area detected by MitoTracker Deep Red. (B) Quantification of MitoSOX per MitoTracker area. n=3, p value calculated by unpaired t test. (C) Western Blot analysis of mitochondrial DNA marker TFAM after treatment with autophagy inhibitor Bafilomycin A (100 nM) and mitophagy inducer Urolithin A (20 µM) for 4 hours. (D) Quantification of TFAM normalized to GAPDH. n=4, p value calculated by two-way ANOVA. (E) Change in TFAM levels from (C). n=4, p value calculated by two-way ANOVA. (F) Live cell imaging of mitochondrial ROS detected by MisoSOX Red and mitochondrial area detected by MitoTracker Green (white outline) after cells were treated with Urolithin A (20 µM) for 5 hours. Scalebar = 10 µm. (G) Quantification of MitoSOX per MitoTracker area. n=1, p value calculated by two-way ANOVA. (H) Western Blot analysis of cleaved Caspase-3 after treatment with Glutamate (100 µM) or Urolithin A (20 µM) for 4 hours. (I) Quantification of Cleaved-Caspase 3 normalized to GAPDH. n=5, p value calculated by two-way ANOVA.

Glutamate excitotoxicity is a key pathogenic mechanism for ALS/FTD as astrocytic glutamate transporters expression is often decreased during disease progression (Silva-Hucha et al., 2026). To determine UBQLN2 P506T iNeuron sensitivity to glutamate, we treated iNeurons for 4 hours with glutamate and measured cell stress by cleavage of Caspase-3. UBQLN2 P506T iNeurons increased cleaved Caspase-3 levels following glutamate addition while wildtype cells were unaffected Urolithin A reduced levels of cleaved Caspase-3, restoring it to less than untreated levels, indicating that removal of excess mitochondria and mtDNA can rescue increased sensitivity to glutamate stress (Figure 4H, I). Together, we interpret that data to suggest that UBQLN2 P506T-induced metabolic differences sensitize iNeurons to ALS/FTD-related stressors.

## Discussion

We have found a unique consequence of proteostasis insufficiency where a mutation in UBQLN2 leads to differences in autophagy cargo selection and a build-up of mtDNA-containing mitochondria in UBQLN2 P506T neurons. This build-up is accompianied by dysregulated metabolism including increased oxygen consumption, a reliance on OXPHOS, and increased production of mitochondrial ROS. Ultimately, this dysfunction sensitizes neurons to ALS/FTD-relevant stresses like glutamate toxicity.

In our UBQLN2 P506T model, we posit that the initiating driver of disease is impaired proteostasis, identified by early increased ubiquitin levels. The observed increased sensitivity to autophagy inhibition suggests that autophagy is a compensatory pathway to the impaired proteostasis on which the neurons rely. Neuronal autophagy regulation is unique due to the high reliance of neurons on autophagy for survival. Autophagy rates are resistant to increases in neurons due the presence of several negative regulators (Chua et al., 2022), and lysosomal biology is also distinctly regulated compared to other cell types as dysfunctional lysosomes rapidly kill neurons (Ferguson, 2019; Nixon, 2024). Thus, we expect that the minimal changes to autophagy flux in the UBQLN2 P506T iNeurons is reflective of the tightly controlled regulation of autophagy and lysosome biogenesis and degradation. However, because of the increased reliance on autophagy in UBQLN2 P506T iNeurons without major increases in autophagy biogenesis and degradative capacity, we hypothesize that the increased engulfment of ubiquitinated proteins or TDP-43 comes at the expense of engulfment of TFAM-positive mitochondria. We propose a model in which early deficits in efficient proteostasis leads to an increased reliance on autophagy to degrade ubiquitinated proteins at the expense of their usual cargo, specifically mitochondria containing mtDNA.

This impairment in proteostasis and increased demand on autophagy precedes classical TDP-43 pathology: despite higher levels of TDP-43, the TDP-43 is not aggregated, nuclear levels remain high, and we did not observe an increase in the localization of TDP-43 with mitochondria. TDP-43 is normally autoregulated, and increased levels of TDP-43 should reduce the translation of *TARDBP* (Avendaño-Vázquez et al., 2012; Xu et al., 2010). Whether the levels of TDP-43 remain high in the UBQLN2 P506T iNeurons over time, or what impact the changes in proteostasis have on *TARDBP* regulation remains unknown.

Neuronal autophagy regulation is unique due to the high reliance of neurons on autophagy for survival. Autophagy rates are resistant to increases in neurons due the presence of several negative regulators (Chua et al., 2022), and lysosomal biology is also distinctly regulated compared to other cell types as dysfunctional lysosomes rapidly kill neurons (Ferguson, 2019; Nixon, 2024). Thus, we expect that the minimal changes to autophagy flux in the UBQLN2 P506T iNeurons is reflective of the tightly controlled regulation of autophagy and lysosome biogenesis and degradation. However, because of the increased reliance on autophagy in UBQLN2 P506T iNeurons without the increase in autophagy biogenesis and degradative capacity, we hypothesize that the increased engulfment of TDP-43 comes at the expense of engulfment of TFAM-positive mitochondria. We propose a model in which early deficits in efficient proteostasis leads to an increased reliance on autophagy to degrade ubiquitinated proteins at the expense of their usual cargo, specifically mitochondria containing mtDNA.In fact, aAutophagy potentially restricts TDP-43 pathology, as we observed more TDP-43 present within the autophagosomes. As autophagy in neurons declines with age (Lim et al., 2024; Stavoe et al., 2019), changes to the rates of biogenesis and the efficiency of degradation could lead to even more intracellular TDP-43, or increased sensitivity to cell stress. We predict that later defects in lysosomal function and impairments to autophagy degradation, caused either by aging or accumulating UBQLN2 loss of function, leads to enhanced cell stress and susceptibility to death.

Overall, we have found that with the increase in mtDNA levels, UBQLN2 P506T neurons shift their preference from glycolysis to mitochondrial oxidative phosphorylation for ATP production at early time points in culture. Other reports of UBQLN2 mutants increasing lipid metabolism due to impaired proteasomal degradation of key enzymes (Liu et al., 2026) suggests that the increase in OXPHOS may be necessary. Whether the increase in mtDNA drives the shift in metabolism, or is supporting a necessary metabolic change remains unclear, and long-term studies of UQBLN2 P506T iNeurons cultured with Urolithin A could address this question. However, the increase in OXPHOS is coupled with increased ROS production. Over time, we anticipate that the increased ROS production, as well as accumulating TDP-43, likely leads to slow accumulation of neuronal stress and damage, which ultimately increases the sensitivity of the neurons to additional age-related stresses, like declines in autophagy efficiency or glutamate toxicity.

Many neuron models with ALS driving mutations in TDP-43 or C9orf72 display an opposite effect, with decreased OCR and shift to glycolysis (Hor et al., 2021; Oliveira et al., 2024). Pathogenic C9orf72, for example, disrupts complex 1 assembly and Poly(GR) promotes degradation of complex V component ATP5A1 (Choi et al., 2019; Wang et al., 2021).We postulate that the shift to glycolysis is reflective of increased ALS/FTD pathology, mitochondrial damage, and neuronal death. Indeed, TDP-43 has been reported to directly interact with mitochondria resulting in morphological changes, impaired protein import, and depolarization, driving key features of ALS/FTD progression (Davis et al., 2018; Wang et al., 2017; Wang et al., 2013; Yu et al., 2020). How pathology-mediated increased reliance on glycolysis interacts with altered proteostasis-driven changes to mtDNA availability in neurons is an important future question to address. We predict that the initial increase in OXPHOS in the UBQLN2 neurons may predispose them to a loss in metabolic capacity when pathology develops.

Key questions remain in our model. How is the metabolic shift supported when translation of OXPHOS components does not seem to be dramatically affected? Are these changes sustainable, or are they corrected over time by reducing transcription or translation of key mediators back to or below baseline levels? What long-term impact would maintained OXPHOS preference or compensatory decrease in OXPHOS regulation have on the metabolic capacity or the ability of the neuron to respond to metabolic stress? While the neurons in culture are exposed to media with glucose levels similar to the measured brain concentration, they exist without the supportive astrocytes which are metabolically coupled to neurons. How do changes in glucose levels or the presence of astrocytes affect the metabolic preference, and can these early metabolic changes be detected in vivo?

In patients, understanding the early metabolic changes to glucose consumption has been a target for development of biomarkers for disease diagnosis and progression. While FDG-PET resolves hypometabolism in early-stage patient and pre-symptomatic C9ORF72 carriers brains, the resolution is not sufficient to determine whether this is due to decreased activity, neuron loss, or truly reflects reduced glucose utilization of neurons (Popuri et al., 2021; Renard et al., 2011). Similarly, the conflicting results measuring circulating mtDNA levels and mutational burden should be interpreted in the context of disease progression. Early increases may be indicative of proteostasis defects, while decreases in levels and increases in mutations may be more reflective of increasing pathological burden or neuron loss. Whether these changes in metabolism are a common consequence of impaired proteostasis, and if they can be detected across other familial or sporadic cases of ALS/FTD, should be further investigated.

Overall, we have demonstrated that UBQLN2 P506T affects neuronal autophagy through cargo selection, leading to a reduction in the engulfment and degradation of mtDNA-containing mitochondria. This build-up of mtDNA-containing mitochondria is accompanied by a preference for OXPHOS and an increase in ROS production. As a result, UBQLN2 P506T iNeurons have increased sensitivity to glutamate stress that can be rescued by restoration of mtDNA levels. Understanding the unique and specific metabolic changes that occur in this early model of ALS/FTD, and the underlying mechanism are a crucial step in understanding not only UBQLN2-associated ALS/FTD, but all neurodegenerative disease where proteostasis is disrupted.

## Methods

### Generation and culture of iPSC-derived cortical-like glutamatergic neurons (iNeurons)

KOLF2.1J UBQLN2 P506T iPSCs were generated by The Jackson Laboratory (cell line UBQLN2 P506T SNV/Y, product code JIPSC001112). These cells as well as the parental line (product code JIPSC001000) were transfected with doxycycline-inducible NGN2 using the Piggybac transposon system and differentiated as previously described(Dou et al., 2023a, 2023b; Fernandopulle et al., 2018). Normal karyotype was confirmed prior to initiation of the studies. iPSCs were cultured in 10 cm plates coated with 1:100 Matrigel (Corning 354277) diluted in cold DMEM/F12 (Gibco 11320). Cells were cultured in mTeSR1 with daily media changes. When cultures reached approximately 50% confluency, cells were passaged by incubating with ReLeSR (StemCell 100-0483) at room temperature for 7 minutes and replated at a 1:6 dilution. iNeurons were cultured in plates coated with 1:100 Poly-L-ornithine hydrobromide (Sigma P3655) overnight at 37° C. The next day, plates were washed twice with water and coated with 1µg/ml Laminin (Corning 354232) diluted in PBS for 1 hour. Cells were plated in iNeuron media: Brainphys (StemCell 05790) supplemented with B27 (Gibco 17504-044) human recombinant BDNF (StemCell 78005), human recombinant GDNF (StemCell 78058), human/mouse recombinant NT-3 (StemCell 78074), and BrdU (40µM). Growth factors were diluted in 0.1% protease-free BSA. Half-media changes (without BrdU) were performed after 7 days. Cells were cultured at 37°C and 5% CO2. Unless otherwise specified, cells were analyzed at DIV14.

### Autophagosome and mitochondria enrichment

Centrifugation protocol was optimized from the protocol detailed in Goldsmith et al., Neuron, 2022. 20-40 million neurons per condition were plated across 2x 15cm plates and pooled prior to centrifugation. Cells were collected in 700 μL of buffered sucrose solution (250mM sucrose, 14mM HEPES, 1mM EDTA, 137mM NaCl, pH 7.4) and homogenized using a 5mL potter-elvehjem tissue grinder manually 10 times on ice. At this point, a fraction was collected to perform mitochondrial fraction enrichment at 4°C, first centrifuged at 2000xg for 10min to remove unlysed cells and nuclei, then the supernatant centrifuged at 7000xg for 15min to pellet mitochondria, which were then resuspended in mitochondria isolation buffer (MIB: 220mM mannitol, 68mM sucrose, 80mM KCl, 0.5mM EGTA, 2mM Mg Acetate, 20mM HEPES, pH 7.4), and re-pelleted and resuspended in MIB twice at 8000xg for 15min. Samples were incubated with Gly-Phe-β-napththylamide (GPN) for 7 minutes at room temperature to destroy lysosomes, and subsequently subjected to three differential centrifugations, first at the interface of 9.5% Nycodenz and 22% Nycodenz at 25,000 rpm for 1 hr in TLS55 rotor, then at the interface of 33% Percoll and 22% Nycodenz at 20,000 rpm for 30 min in TLS55 rotor, and finally through 30% Optiprep at 29,000 rpm for 10 min in TLS55 rotor. AV enriched fractions were then lysed in RIPA (25mM Tris-HCl pH 7.6, 150 mM NaCl, 5mM EDTA, 1% NP-40, 1% Sodium deoxycholate, and 1% SDS) supplemented with protease (Thermo 87786) and phosphatase (Thermo 78428) inhibitors.

### Live-cell imaging of iNeurons

Autophagosome/autolysosome staining was performed using the Dojindo DAP and DAL kit, following the provided protocol. Briefly, the stock dyes in at 100μM DMSO were diluted in 1:4000 for a final concentration of 25nM. The cells were incubated for 30 minutes with the dyes and then washed and imaged in imaging media.

For the Mitochondrial Superoxide assay, cells were plated in 96-well plates (ibidi) in neuron media. On day 14 post differentiation, cells were treated with the drugs (UroA 20μM.) indicated for 5 hours. MitoSOX (green or red) (Thermo M36006 and M36008) and MitoTracker (green or deep red) (Thermo M7514 and M22426) dye was added for 30 minutes before imaging with the A1R-HD Nikon confocal outfitted with live-imaging equipment to keep cells at 37°C and 5% CO_2_. Image analysis was performed using FIJI to quantify MitoSOX fluorescence within MitoTracker area.

### Immunocytochemistry

Cells were fixed with 2% Paraformaldehyde (PFA) in 1X PBS for 15 minutes, permeabilized with 0.1% Saponin in 1X PBS for 15 minutes, and blocked in ICC Buffer (5% normal goat serum, 1% BSA, 0.05% Triton-X) for 1 hour. Cells were incubated with primary antibodies overnight: UBQLN2 (CS885509), TDP-43 (ProteinTech 18420-1-AP), TFAM (Abcam 307302), TOMM20 (Abcam 186735), Ubiquitin (StressMarq SMC-214), v-Glut1 (Abcam 227805), Neurofilament Heavy chain (AvesLabs NFH), Beta-Tubulin 3 (AvesLabs TUJ), anti-DNA (Sigma CBL186). Cells were stained with secondary antibodies for 1 hour: Goat anti-Rabbit IgG, Oregon Green 488 (Thermo O-11038), Goat anti-Mouse IgG, Alexa Fluor 568 (Thermo A-11004), Goat anti-Chicken IgY, Alexa Fluor 647 (Thermo A-21449). Cells washed three times with 1X PBS and counterstained with Hoechst 33342 (Invitrogen H21492). Images were collected using the A1R-HD Nikon confocal. Image analysis was performed using FIJI.

### Immunoblotting

Cells were treated with indicated drugs before being gently washed with 1X PBS and scraped at room temperature using RIPA Buffer (25mM Tris-HCl pH 7.6, 150 mM NaCl, 5mM EDTA, 1% NP-40, 1% Sodium deoxycholate, and 1% SDS) supplemented with protease (Thermo 87786) and phosphatase (Thermo 78428) inhibitors. Samples were left at -20° C overnight and centrifuged at 20,000 RCF for 20 minutes at 4° C. For the soluble and insoluble fractions, samples were lysed with RIPA buffer and cleared by centrifugation. The detergent pellet was washed once with RIPA buffer and extracted with urea buffer (8M urea, 75mM NaCl, 50mM TrisHCl, 2% SDS) of equal volume to the RIPA buffer. The solubilized pellet was sonicated for 10 cycles, 30 seconds on, 30 seconds off in a sonicator water bath. Protein concentration was determined with Pierce BCA Protein Assay kit (ThermoFisher, 23225) and 20µg of protein lysate (or equal volume of detergent insoluble fraction) was resuspended in 4X denaturation buffer (4% SDS, 50% glycerol, 20% beta-mercaptoethanol) and incubated at 95°C for 5 minutes. Samples were loaded onto a 4–20% Mini-PROTEAN TGX Precast Protein Gel (Biorad 4561096) and transferred to a 0.45µm PVDF membrane (Sigma IPFL00010). Total protein was stained with Revert Total Protein Stain (Licor 926-11011). Membranes were blocked with EveryBlot blocking buffer (BioRad 12010020) for 5 minutes and then incubated at 4°C overnight with primary antibodies diluted in blocking buffer: TDP-43 (ProteinTech 18420-1-AP), UBQLN2 (CS885509), TFAM (Abcam 307302), TOMM20 (Abcam 186735), GAPDH (GTX627408), β-Actin (CS4967), LC3B (Novus NB100-2220), OXPHOS cocktail (ProteinTech PK30006), cleaved caspase 3 (CS9664), p62/SQSTM1 (Proteintech 18420-1-AP). The next day, membranes were incubated with secondary antibodies in blocking buffer for 1 hour at room temperature: 680RD Donkey anti-Rabbit (Licor 926-68073), 800CW Donkey anti-Mouse (Licor 926-32212). Membranes were washed with TBS-T and imaged with the LiCor Odyssey. Immunoblot quantification was performed with Image Studio (LicorBio).

### EdU incorporation assay

iNeurons were incubated with 10µM EdU for the time indicated. Cells were fixed in 2% PFA and permeabilized with 0.1% Saponin. Click-iT™ Plus EdU Cell Proliferation Kit for Imaging, Alexa Fluor™ 647 dye (Invitrogen C10640) was used according to manufacturer’s instruction to detect newly synthesized DNA. Cells were stained with TOMM20 mitochondrial marker as described above and imaged using the A1R-HD Nikon confocal. Image analysis was performed using FIJI.

### ATP assay

Intracellular ATP was measured with the Dojindo Glycolysis/Oxidative phosphorylation Assay kit (G270) according to manufacturer’s instruction. Briefly, cells in a 96-well white microplate were treated with Oligomycin (10 µM) for 5 hours. Cells were lysed with ATP assay buffer and mixed on an orbital shaker for 2 minutes. Plates were incubated at room temperature for 10 additional minutes before luminescence was recorded using the Promega GloMax Discover plate reader.

### Resipher Real-time OCR monitoring

Neurons were plated on a flat-bottom 96-well plate in 100µl of neuron media. Oxygen consumption was continuously monitored for 7 days by the Resipher platform (Lucid Scientific) and oxygen consumption rate (OCR) was calculated using the Resipher software (Lucid Scientific).

## Acknowledgements

This work was supported by TargetALS (ALS FS-2024-SBF-S1). Imaging was performed with assistance from the Bioimaging Shared Resource of the Sidney Kimmel Comprehensive Cancer Center (NCI 5 P30 CA-56036).

---

**Supplemental Figure 1:**
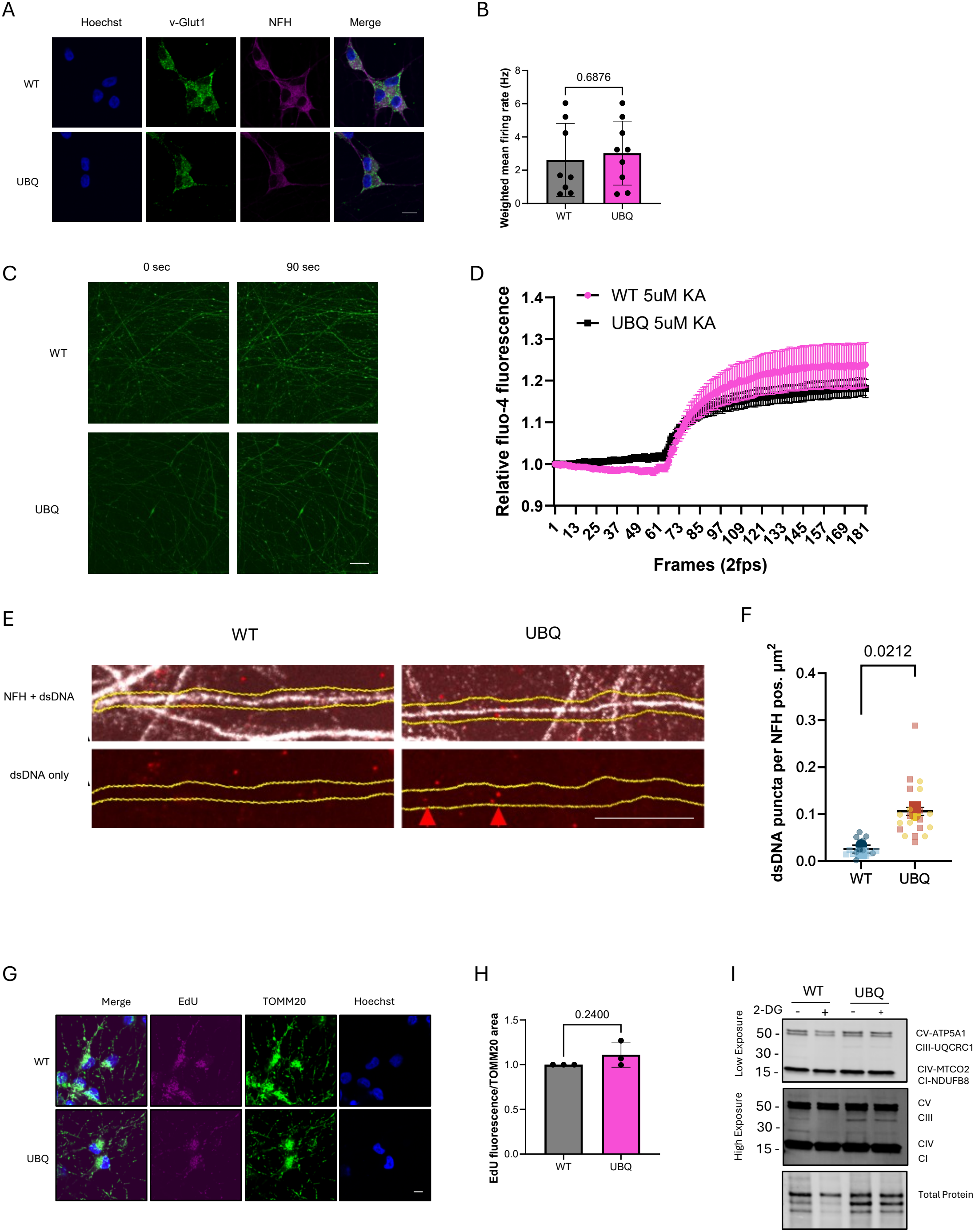
UBQLN2 P506T iNeurons do not have differences in synaptic activity, mtDNA replication, or expression of OXPHOS proteins. (A) Representative ICC of cortical neuron marker v-Glut1. (B) Mean firing rate (Hz) after cells were cultured on a Multi-Electrode Array (MEA) plate for 4 weeks (DIV 31). n=1, p value calculated by unpaired t test. (C) Live-cell calcium imaging with Fluo-4 AM after addition of Kainic Acid at 30s. Scalebar = 40 µm. (D) Quantification of Fluo-4 AM signal normalized to time 0s. (E) ICC analysis of double-stranded DNA and Neurofilament Heavy Chain. Red arrows indicated dsDNA puncta. Scalebar = 15 µm. (F) Quantification of dsDNA puncta per NFH area. n=2, p value calculated by unpaired t test. (G) EdU incorporation after 24 hours treatment Edu (10 µM) Scalebar = 10 µm. (H) Quantification of EdU fluorescence per TOMM20 area. n=3, p value calculated by unpaired t test. (I) Western Blot analysis of OXPHOS proteins before and after 2-DG (22.5 mM) for 16 hours.

